# Gut Microbiome Dynamics in Wistar and Sprague Dawley Rats Under High-Fat High Sucrose Diet in an osteoarthritis model

**DOI:** 10.64898/2026.12.14.773873

**Authors:** Lady Johanna Forero Rodriguez, Kelly Warmink, Shipin Zhang, Harrie Weinans, Kari K Eklund, Jaqueline Lourdes Rios, Goncalo Barreto

## Abstract

The gut microbiota contributes to host metabolism and inflammation, but differences between rat strains during high-fat, high-sucrose (HFHS) feeding remain poorly understood. We compared gut microbiota composition and predicted functional profiles in Wistar Han and Sprague-Dawley rats from a previously characterized osteoarthritis (OA) experiment. Male Wistar Han (n = 8) and Sprague-Dawley (n = 8) rats received an HFHS diet for 24 weeks and underwent groove or sham surgery at week 12. Fecal samples collected at baseline and weeks 12 and 24 were analyzed by 16S rRNA sequencing. Two baseline samples from Wistar rats were excluded due to insufficient DNA quality. Associations with surgical procedure, lipopolysaccharide (LPS), and zonulin were assessed using diversity analyses and MaAsLin2. Relationships with joint and other host parameters were examined using correlation analyses, and functional potential was inferred using PICRUSt2. The strains differed in microbial diversity and composition at baseline, with Wistar rats showing more pronounced compositional changes. A decline in *Prevotella* abundance was accompanied by an increase in Clostridium cluster XIVa abundance at week 12. At week 24, Wistar rats maintained elevated cluster XIVa abundance and showed enrichment of predicted pentose phosphate and biosynthesis-related pathways. No significant associations with surgical procedure, LPS, or zonulin were detected. Correlations with joint and other host parameters did not remain significant after correction for multiple testing. These findings highlight strain-associated differences in gut microbiota composition and predicted functional potential over the course of HFHS feeding in an experimental OA setting, while their relationship with joint degeneration remains unconfirmed.

**Importance:** The intestinal microbiome is a dynamic ecosystem that interacts with its host and contributes to metabolism, immune regulation, and intestinal barrier function. Changes in these interactions may be relevant to osteoarthritis, but their study requires an understanding of the microbial differences between animal models. We found that Wistar and Sprague-Dawley rats differed in their gut microbiota before surgery and showed distinct microbial patterns during high-fat, high-sucrose feeding. Wistar rats also showed increased predicted biosynthetic potential at week 24. However, we did not detect significant associations with surgical procedure or intestinal barrier-related markers, and correlations with joint damage did not remain significant after correction for multiple testing. These findings emphasize the importance of considering rat strain and baseline microbiota when investigating the relationship between gut microorganisms and joint health.

## Introduction

The intestinal microbiome is a dynamic and interactive ecosystem that constantly communicates with its host. Through complex networks, it influences essential functions such as metabolism, immune regulation, and the maintenance of the intestinal barrier. When this communication changes and the balance of microbial communities is disrupted, it can lead to metabolic disorders, immune changes in the function of immune system, and increased intestinal permeability^1^

Zonulin and serum lipopolysaccharide (LPS) act as biomarkers of intestinal permeability. Zonulin regulates the opening and closing of tight junctions between intestinal cells, while serum LPS reflects the passage of bacterial material into the bloodstream ^2^. Elevated circulating LPS levels indicate greater bacterial translocation, which can promote systemic inflammation and contribute to the development or worsening of diseases, including rheumatic diseases and osteoarthritis (OA) and other inflammatory joint disorders ^3^.

A challenge in microbiome research in OA is the natural differences between animal strains commonly used in OA models. Laboratory rats, especially Wistar and Sprague Dawley, show important differences in growth and tissue responses ^4,5^. These differences go beyond body weight and bone physiology, they also reflect how tissues react to metabolic and inflammatory stress. Under a high-fat, high-sucrose diet, as used in the present study following Warmink et al., Sprague Dawley rats gain more weight, develop more severe joint damage, and show stronger local inflammation, while Wistar rats present milder changes in bone and synovial tissue ^6^. These strain differences may be partially explained by variations in their intestinal microbiome composition. The gut-joint axis represents a bidirectional communication system in which intestinal bacteria generate metabolites and other products that can be taken by the host and trigger a response. Through this mechanism, the gut microbiota may modulate systemic and joint inflammation, potentially contributing to OA development or progression. However, evidence supporting the microbiome role in OA is still emerging ^3,7,8^.

Therefore, this study aimed to characterize the dynamics of the intestinal microbiota in two rat strains, Wistar and Sprague Dawley, across three time points (0, 12, and 24 weeks) under an obesogenic diet and an induction of small cartilage damage after 12 weeks. It was determined whether the observed changes in microbial taxa are associated with strain, body weight, or intestinal permeability biomarkers such as zonulin and LPS.

## Materials and Methods

### Animals and experimental design

This study reports a post hoc analysis of fecal samples from previously published diet-induced osteoarthritis animal models by Warmink et al ^6,9^. In short, sixteen male rats were included in this study: eight Wistar-Han and eight Sprague-Dawley rats, all 12 weeks old at baseline. All animals were obtained from a certified breeder (Charles-River, Sulzfeld, Germany) and acclimatized for one week prior to the start of experiment. Rats were housed in pairs under controlled conditions (22 ± 2°C, 55 ± 10% humidity, 12-hour light/dark cycle) with ad libitum access to water and a high-fat/high-sucrose (HFHS) diet ((customized diet “EF HS D12451 mod.”; 20 kcal% protein, 40 kcal% fat of which 94% pork lard, 40 kcal% carbohydrates of which 83% sucrose, Sniff Bio-Services, Soest, the Netherlands), consistent with the protocol described in Warmink et al ^6^. All animals received the HFHS diet for 24 weeks to model diet-induced metabolic and joint changes. This experiment was approved by the Utrecht University Medical Ethical Committee for animal studies (license AVD115002016490) and was in compliance with European Community specifications regarding the use of laboratory animals.

### Osteoarthritis induction

OA was surgically induced in five animals of each group at week 12 using the groove model under isoflurane anesthesia (4% induction, 2–3% maintenance), where local cartilage damage was induced in the right knee joint by making longitudinal grooves on the femoral condyles and trochlea, as described previously ^10^. Sham surgeries were performed in 3 animals of each group, with an identical procedure apart from the cartilage grooves. In all animals the contralateral limb served as an unoperated control. Buprenorphine (0.01 mg/kg, subcutaneously) was administered once preoperative for analgesia.

### Fecal sample collection

Fecal samples were collected at baseline (week 0), pre-surgery (week 12), and endpoint (week 24). Rats were placed individually (maximum 30 minutes) in a clean cage without bedding. Fecal samples were collected immediately after defecation, placed in an Eppendorf tube and kept on dry ice before storing at –80°C. Genomic DNA was extracted using the Qiagen PowerSoil kit with bead-beating to maximize bacterial lysis.

### Serum LPS bioactivity assay

Serum LPS bioactivity was quantified via TLR4 activation using HEK-Blue™ hTLR4 SEAP reporter cells (InvivoGen, San Diego, CA, USA), as previously described ^11^. Cells were seeded at a density of 70,000 per well in 384-well plates containing 25 μl of culture medium. Serum samples (2.5 μl) were added in duplicate to achieve a final concentration of 1% (v/v) per well.

To confirm the LPS-specificity of the observed TLR4 activation, a parallel set of duplicate wells was treated with 0.01 mg/ml polymyxin B (InvivoGen), an LPS-neutralizing agent. Human AB serum at 1% (v/v; Sigma-Aldrich) served as a negative control. A standard curve was generated using serial dilutions of LPS-B5 Ultrapure from *Escherichia coli* O55:B5 (InvivoGen), prepared in endotoxin-free water containing 1% human AB serum. Following 24 h of incubation at 37°C, 10 μl/well of QUANTI-Blue™ SEAP substrate (InvivoGen) was added, and plates were incubated for an additional 6 h at 37°C prior to absorbance measurement using a BMG Pherastar FS microplate reader (BMG LABTECH, Germany).

LPS-specific TLR4 activation was calculated by subtracting residual activity in polymyxin B-treated wells from total TLR4 activation, with values interpolated against a linear standard curve.

### Zonulin enzyme-linked immunosorbent assay

Serum zonulin concentrations (1:10 dilution) were determined by sandwich enzyme-linked immunosorbent assay (ELISA; cat. E-EL-H5560, Elabscience, USA), in accordance with the manufacturer’s instructions. Absorbance was measured at 450 nm, with wavelength correction at 540 nm, using a BMG Pherastar FS microplate reader (BMG LABTECH, Germany).

All assays were performed in high-throughput screening (HTS) format at the High Throughput Biomedicine unit, Institute for Molecular Medicine Finland (FIMM). Reagent and liquid dispensing were carried out using a CERTUS FLEX dispenser (Fritz Gyger AG, Germany), serum sample dispensing using an ECHO 650 acoustic dispenser (Labcyte, USA) or manually, and plate washing using an EL406 plate washer (Agilent BioTek, USA).

### 16S rRNA Gene Sequencing and Microbiome Analyses

The 16S rRNA V4 region was sequenced using Illumina MiSeq and processed with DADA2 and SILVA 138. Alpha diversity was assessed using phyloseq and mixed-effects models. Beta diversity was evaluated using Aitchison distances, PERMANOVA, and dispersion tests. Differential taxonomic associations were assessed using MaAsLin2^12^, adjusting for relevant covariates. Biomarker associations were examined using strain-specific Spearman correlations. Functional profiles were predicted using PICRUSt2, and differential MetaCyc pathways were analyzed using DESeq2^13^. Genus contributions to pathways were visualized using networks and Sankey diagrams. Multiple comparisons were corrected using the Benjamini–Hochberg procedure. Detailed methods are provided in the supplemental methods material.

## Results

### Taxonomic Composition and Prevalence

Two baseline samples from Wistar rats were excluded from the microbiota analysis due to insufficient DNA quality. The global dataset comprised 6 phyla, 11 orders, 26 families, and 74 genera. At the phylum level, gut microbiota was dominated by Firmicutes and Bacteroidetes in both strains across all time points (Figure 1A).

**Figure 1.**
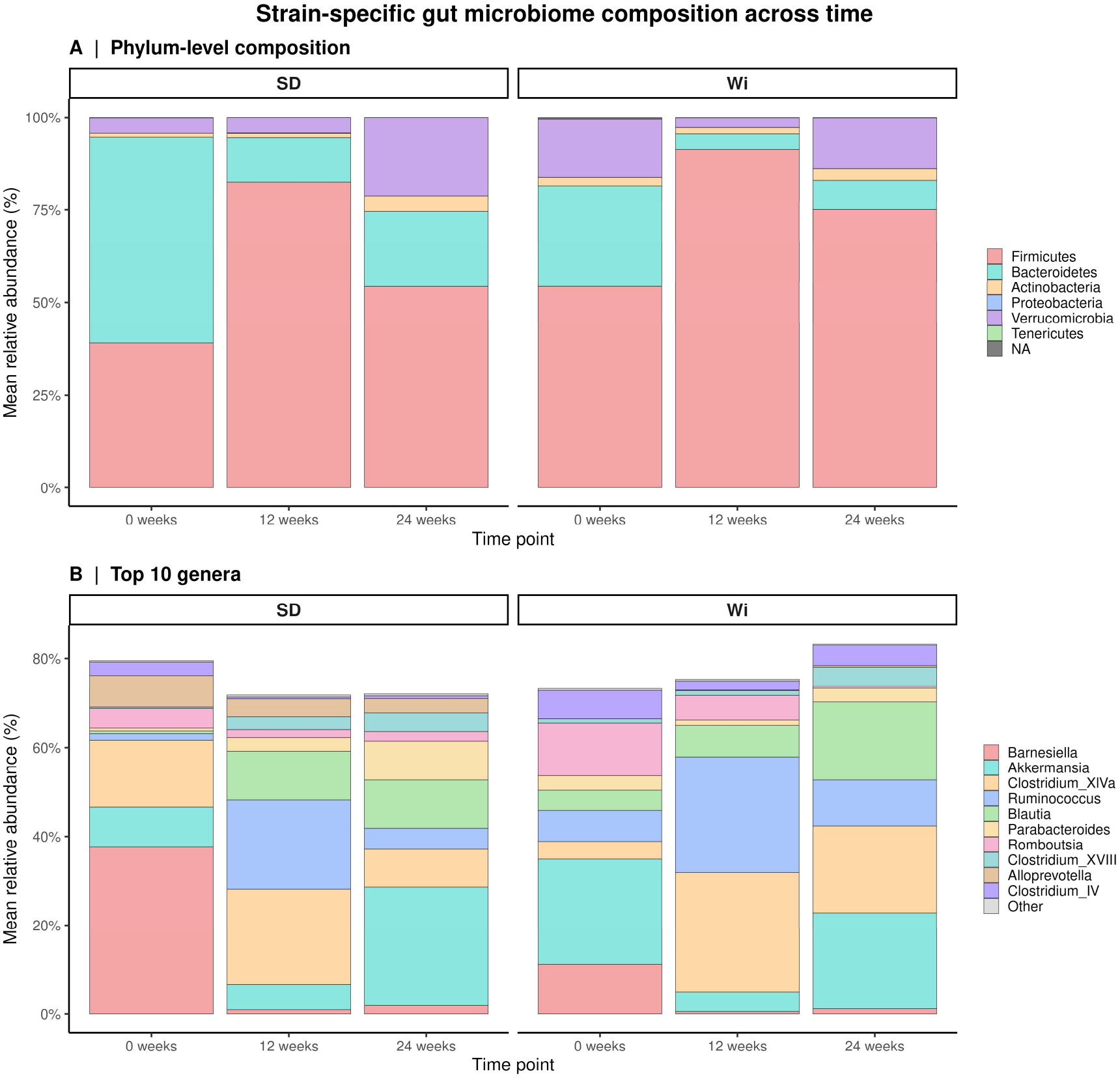
Taxonomic composition of the gut rat microbiome. A. Phylum-level composition by strain. Relative abundance of major bacterial phyla across experimental groups, stratified by strain and across time under HFS diet. B. Relative abundance of the top 10 most abundant genera across strains and timepoints.

Overall (pooling all time points) Wistar Han (Wi) rats exhibited a higher relative abundance of Firmicutes (68.4%) compared to Sprague-Dawley (SD) rats (58.6%), whereas SD rats displayed greater representation of Bacteroidetes (29.3%) relative to Wi animals (18.5%). Verrucomicrobia family contributed approximately 9.9% in SD and 8.3% Wi rats, while Actinobacteria were more abundant in Wi (4.3%) than SD (2.2%). Minor phyla, including Proteobacteria and Tenericutes, were detected at low relative abundances (<0.2%) (Figure 1A).

At the genus level, 74 genera were identified. The most abundant genera across strains included *Akkermansia*, *Clostridium_XlVa*, *Ruminococcus*, *Barnesiella*, and *Blautia*. Notably, *Akkermansia* represented the single most abundant genus overall (27.3% combined relative abundance), followed by members of the *Clostridium* clusters and *Ruminococcus* (Figure 1B).

### Alpha diversity exhibits strain-dependent longitudinal dynamics

Alpha diversity at baseline (Shannon, Wilcoxon p < 0.05) indicated that SD and Wi strains differed significantly, this strain effect was found significant across time points for Shannon, Chao1, and Observed ASVs (linear mixed effects models, FDR-corrected supplementary table 1). Chao1 richness showed a significant Strain × Time interaction (F = 20.60, FDR-corrected 2.12e-06), which indicates divergent richness trajectories between strains. Simpson and Pielou diversity index evenness did not differ significantly between strains at any time point. Evenness, estimated using Pielou’s index, describes how uniformly abundance is distributed among the taxa present, independent of the richness. Simpson index is more sensitive to the relative dominance of the most abundant taxa, complements Pielou’s evenness when assessing whether a small number of taxa disproportionately dominate the community. ^14^

Shannon diversity mixed-effects modeling revealed a significant main effect of strain (F = 7.01, FDR = 0.02), indicating overall differences in microbial diversity between rat strains (Figure 2 and supplementary table 1). Although time alone and Time × Strain interaction did not reach statistical significance, a significant difference at baseline was confirmed by Wilcoxon test (Supplementary table 1 and 2 and supplementary figure 1). Although Shannon and Simpson indices integrate both richness and evenness and are therefore sensitive to changes in either component, Shannon diversity weights rare taxa more heavily. ^14^

**Figure 2.**
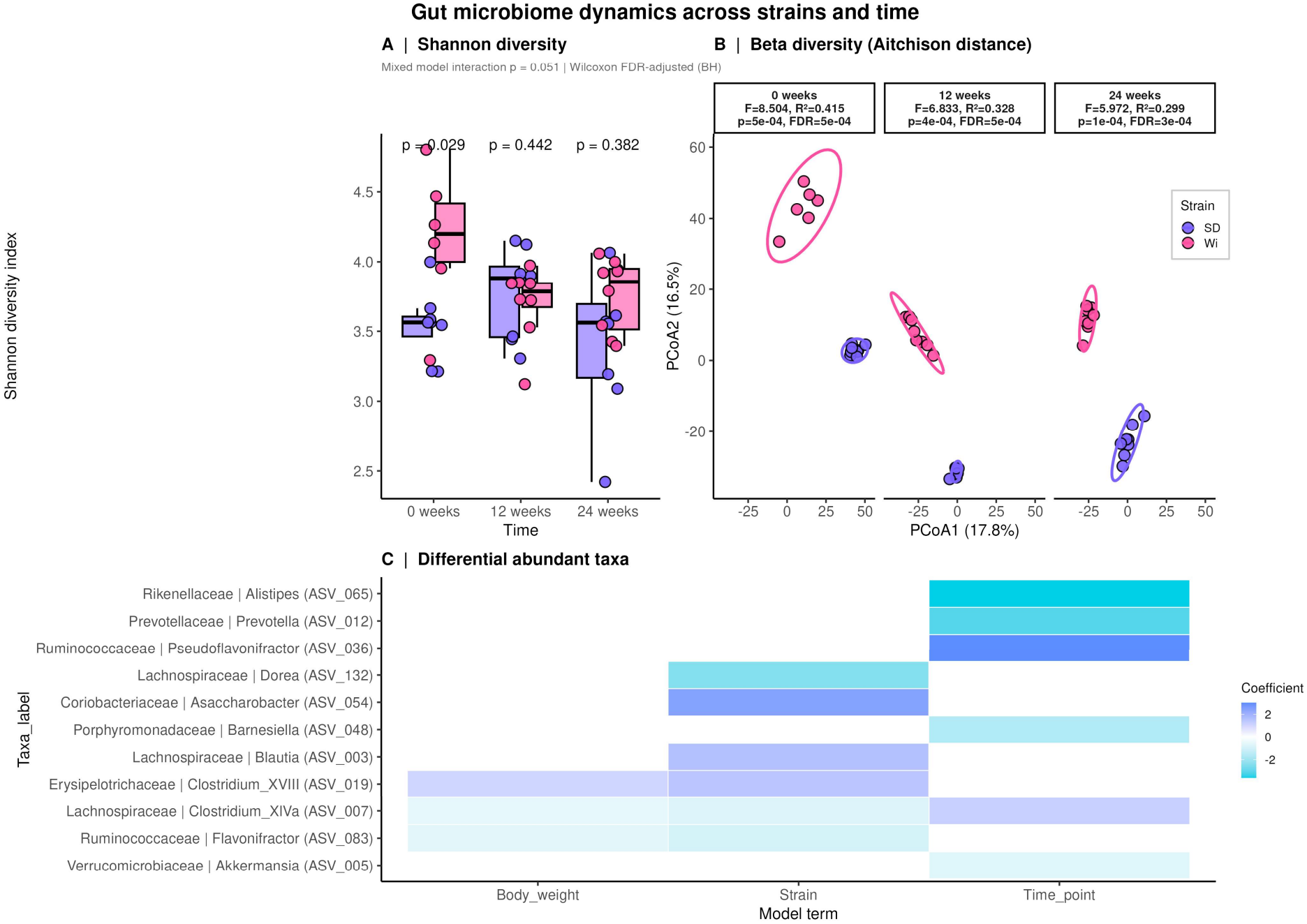
Microbial diversity and association analysis under HFHS conditions. (A) Alpha diversity metrics were compared between experimental groups across timepoints. (B) Beta diversity Principal coordinates analysis (PCoA) based on Aitchison distance showed clustering primarily driven by timepoint rather than strain. PERMANOVA analysis indicated a significant effect of time. (C) Microbial associations (weight-adjusted model). Heatmap showing the top microbial taxa associated with model variables (Strain, Time point, and Weight) based on MaAsLin2 analysis adjusted for host weight. Taxa were selected according to the lowest adjusted p-values (q-values). Color intensity represents the direction and magnitude of the associations (model coefficients).

### Surgical status (groove vs. sham) does not shape microbiome diversity

No significant effects of surgery status were observed on Shannon, Chao1, Pielou evenness or Simpson diversity at 24 weeks p > 0.13), nor were any Strain × Surgery interactions detected (Supplementary Table 3).

### Beta diversity confirms strain-dependent divergence over time

Aitchison distance-based PCoA revealed a compositional separation between SD and Wistar rats at baseline, week 12, and week 24 (Figure 2).

Both strain and time point significantly shaped microbial community composition. Strain accounted for 16.5% (F = 6.72, p < 0.001) of total variance, while time point explained 20.2% (F = 10.95, p < 0.001). A significant Time × Strain interaction was detected (F = 4.39, R² = 0.114, p < 0.001), indicating that changes in microbial composition over time differed between SD and Wi rats (supplementary table 4).

To further examine this interaction, stratified PERMANOVA was performed independently at each time point. Strain differences were significant at 0 weeks (F =8.504, R² = 0.415, FDR = 7e-04), 12 weeks (F = 6.833, R² = 0.328, FDR = 6e-04), and 24 weeks (F = 5.972, R² = 0.299, FDR = 6e-04), indicating that differences in microbial composition between strains were already present at baseline (Supplementary Table 4b).

Multivariate dispersion analysis (betadisper) indicates homogeneous within-group variance for strain (F = 0.79, p = 0.379) and time point (F = 2.24, p = 0.119) independently. However, a significant dispersion effect was detected in strain-time combinations (F = 4.44, p = 0.003) (Supplementary Table 5), which indicates that within-group variability differed across groups at specific time points, where some individuals show greater microbial shifts than others. While this does not invalidate the PERMANOVA findings, it indicates that the observed compositional differences may partially reflect changes in community dispersion.

### Osteoarthritis surgical induction does not alter global diversity metrics

At 24 weeks, PERMANOVA analysis evaluating strain and surgical status showed no significant Strain × Surgery interaction (R² = 0.0518, p = 0.341). These analyses did not detect statistically significant differences in overall microbial community structure between groove and sham-surgery in the rats (supplementary table 6).

### Multivariable association modeling identifies temporal and strain related microbial signatures

To identify which microbial taxa is associated with host and experimental variables, we performed multivariable modeling using MaAsLin2. This reflects temporal effects and progressive shifts in microbial composition across 0, 12, and 24 weeks, indicating a dynamic restructuring of the gut microbiota over time (Supplementary table 7). Independent of temporal changes, taxa were significantly associated with host strain (Wi vs SD), demonstrating genotype-dependent differences in microbial composition. These strain-associated taxa support strain as a major determinant of microbiome structure Table 1 and Figures 4 and 5).

**Figure 4.**
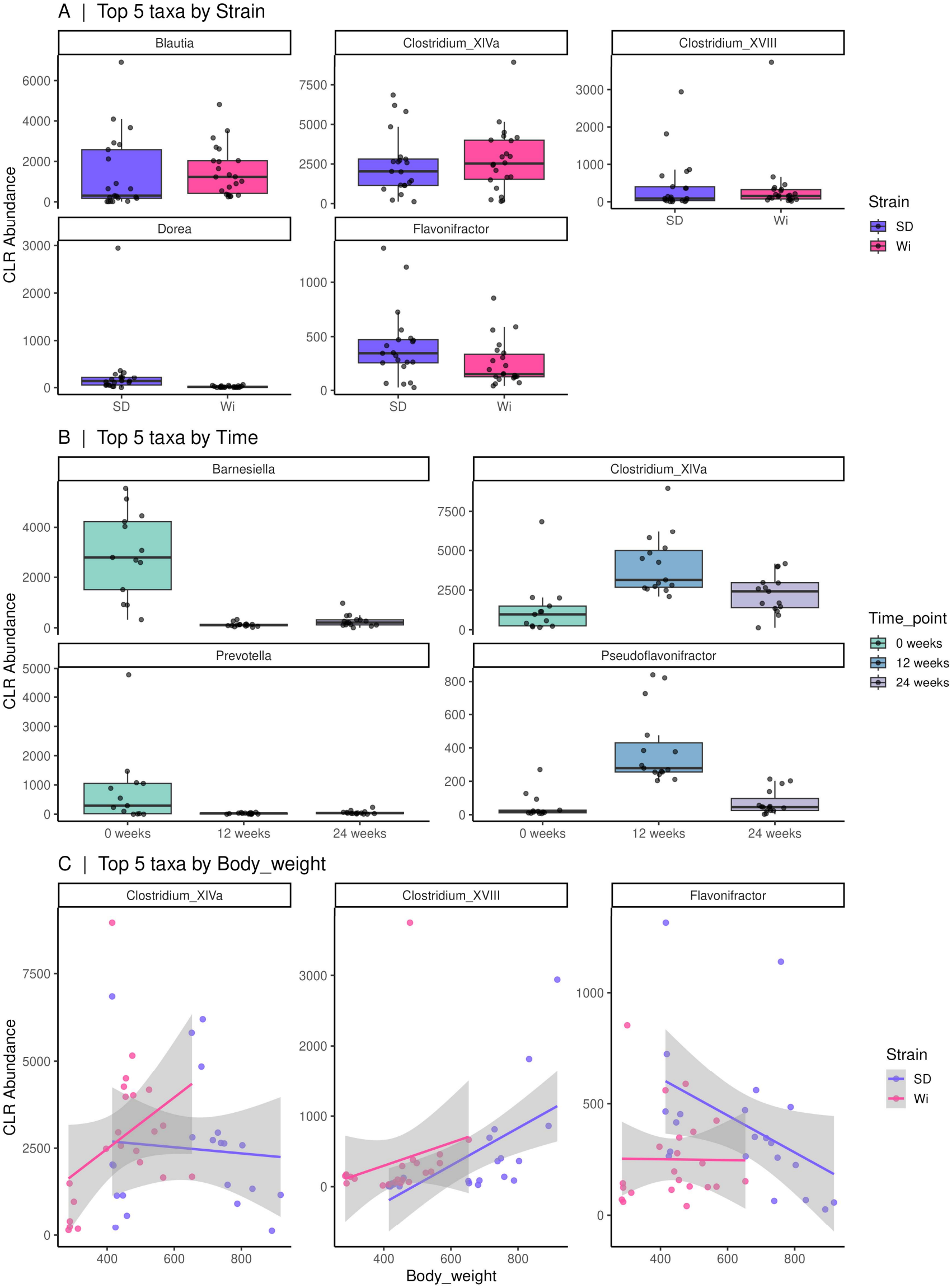
Differentially abundant taxa associated with strain, time, and body mass. Top differentially abundant taxa identified by MaAsLin2 linear mixed models. (A) Top 5 taxa significantly associated with rat strain (SD vs Wi), ranked by effect size. (B) Top 4 Taxa significantly associated with time point. (C) Taxa significantly associated with body mass changes.

**Figure 5.**
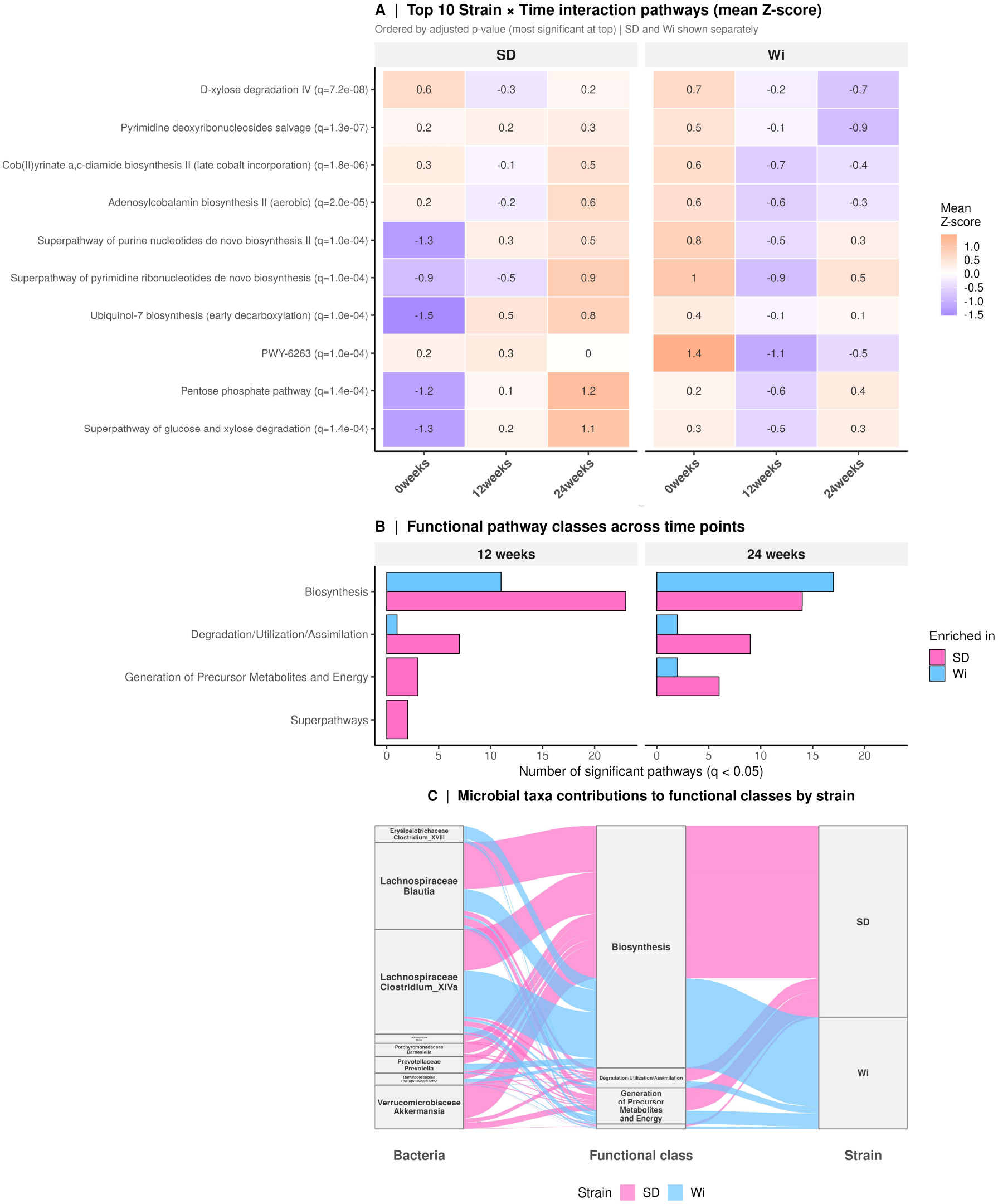
Strain-dependent temporal remodeling of predicted gut microbiome functional pathways. (A) Heatmap of the mean variance-stabilized abundance (Z-score) of the top 20 functional pathways with significant Strain × Time interaction effects (DESeq2, q < 0.05, adjusted for body mass), shown separately for SD and Wi rats across three time points (0, 12, and 24 weeks). Pathways are ordered by adjusted p-value from most to least significant (top to bottom). Color intensity indicates relative pathway abundance within each strain group; purple indicates lower and orange indicates higher relative abundance. (B) Bar plot summarizing the number of predicted functional pathways with significant Strain × Time interaction effects at each time point, stratified by strain enrichment direction and grouped by MetaCyc functional class. (C) Sankey diagram illustrating the predicted functional contributions of the top 8 microbial taxa (previously identified as differentially abundant by MaAsLin2 (q < 0.05) to MetaCyc functional classes, stratified by strain. Flow width is proportional to the total predicted functional contribution of each taxon to pathways within each class. All functional pathway abundances were predicted using PiCRUSt2 from 16S rRNA amplicon sequencing data.

**Table 1.** Significant taxa associated with host strain and time point.

| **ASV_label** | **Variable** | **Direction** | **Coefficient** | **qval** |
|---|---|---|---|---|
| **Lachnospiraceae \| Clostridium_XlVa (ASV_007)** | Strain | Enriched in SD | -0.7546 | 0.00812 |
| **Lachnospiraceae \| Blautia (ASV_003)** | Strain | Enriched in Wi | 1.6154 | 0.02223 |
| **Lachnospiraceae \| Dorea (ASV_132)** | Strain | Enriched in SD | -2.4535 | 0.03106 |
| **Ruminococcaceae \| Flavonifractor (ASV_083)** | Strain | Enriched in SD | -0.9554 | 0.03106 |
| **Erysipelotrichaceae \| Clostridium_XVIII (ASV_019)** | Strain | Enriched in Wi | 1.4867 | 0.03723 |
| **Coriobacteriaceae \| Asaccharobacter (ASV_054)** | Strain | Enriched in Wi | 2.4498 | 0.04193 |
| **Lachnospiraceae \| Clostridium_XlVa (ASV_007)** | Time_point (12 weeks) | Enriched in Wi | 1.1387 | 0.00014 |
| **Porphyromonadaceae \| Barnesiella (ASV_048)** | Time_point | Enriched in SD | -1.6297 | 0.00018 |
| **Lachnospiraceae \| Clostridium_XlVa (ASV_007)** | Time_point (24 weeks) | Enriched in Wi | 1.21718230559789 | 0.00112 |
| **Prevotellaceae \| Prevotella (ASV_012)** | Time_point | Enriched in SD | -3.10128631834621 | 0.00812 |
| **Ruminococcaceae \| Pseudoflavonifractor (ASV_036)** | Time_point | Enriched in Wi | 3.02803234036268 | 0.03106 |
| **Rikenellaceae \| Alistipes (ASV_065)** | Time_point | Enriched in SD | -3.59743125897195 | 0.03467 |
| **Verrucomicrobiaceae \| Akkermansia (ASV_005)** | Time_point | Enriched in SD | -0.702925339187765 | 0.04193 |
| **Lachnospiraceae \| Clostridium_XlVa (ASV_007)** | Body mass | Enriched in SD | -0.553643872682728 | 0.00554 |
| **Erysipelotrichaceae \| Clostridium_XVIII (ASV_019)** | Body mass | Enriched in Wi | 1.05587768843815 | 0.03106 |
| **Ruminococcaceae \| Flavonifractor (ASV_083)** | Body mass | Enriched in SD | -0.611900926936666 | 0.04193 |

Some of the top changes showed, for instance, *Barnesiella* is negatively associated with timepoint, whereas taxa such as *Clostridium XIVa* has a positive association with strain and a negative association with timepoint in SD rats. In contrast, *Clostridium XVIII* displayed positive associations with Wi strain and weight, highlighting their link to host metabolic status.

Overall, the inclusion of Body mass revealed that microbial variation is influenced by a combination of strain, temporal dynamics, and metabolic state. Together, these findings demonstrate that microbial differences initially attributed to strain are partially mediated by host physiology, and that under HFHS conditions, SD and Wi follow distinct trajectories: SD exhibits a time-driven restructuring of the microbiome, whereas Wi displays a microbiome more tightly coupled to host metabolic state (Supplementary table 7 and Figure 4)

### Microbial associations with circulating LPS bioactivity and intestinal permeability marker zonulin

In the zonulin model, 7 ASVs were associated with strain, 13 with time point, and 2 with their interaction (q < 0.05). No ASVs were significantly associated with circulating zonulin after FDR correction, although 6 showed nominal associations (p < 0.05), including Ruminococcus. For LPS, 2 ASVs (Pseudoflavonifractor and Oscillibacter) showed significant associations (q < 0.05), although these findings should be interpreted cautiously given the low LPS bioactivity at weeks 12 and 24 (Supplementary Tables 8–9).

### Osteoarthritis surgical induction does not associates with microbial shifts at 24 weeks

Similar to alpha and beta diversity, no significantly associated taxa were found with surgery status (q < 0.05), no significant differences in taxon relative abundances were detected between the two surgical groups (supplementary table 10).

### Correlation between genus-level relative abundances and Host Disease Parameters

Exploratory Spearman correlation analyses were performed between genus-level relative abundances and host variables at 24 weeks, separately for each strain. No correlations remained significant after FDR correction; however, several nominal associations (p < 0.05, non-corrected) were identified (Supplementary Table 11, Supplementary Figure 4).

Microbial taxa were nominal associated with metabolic variables, including triglyceride levels and Homeostatic Model Assessment of Insulin Resistance (HOMA-IR). Several nominal negative correlations were identified, although these were observed only at the nominal *p*-value level and did not remain significant after FDR correction.

### Functional remodeling of the microbiome across time and strain

To assess functional differences between strains, we predicted microbial metabolic pathways using PICRUSt2 and analyzed their associations with strain, time point, and their interaction using DESeq2. We identified 240 significantly different pathways (FDR < 0.05), primarily involved in amino acid and nucleotide biosynthesis. Most differences were associated with strain and week 12, followed by strain–time interactions, while fewer were associated with week 24 or body mass. Given these findings, subsequent analyses focused on strain–time interactions (Figure 5, Table 2, and Supplementary Table 12).

**Table 2.**
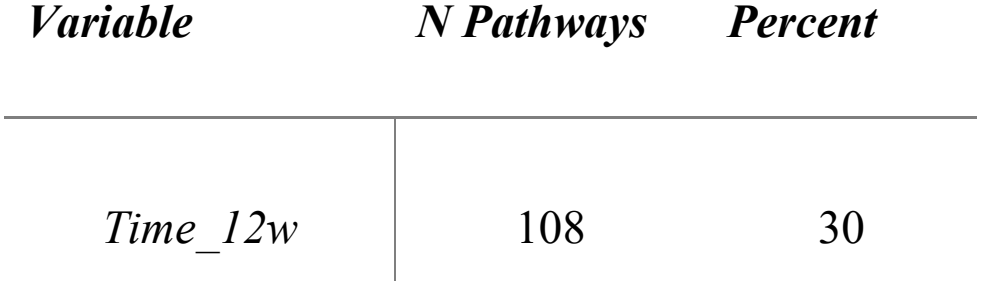
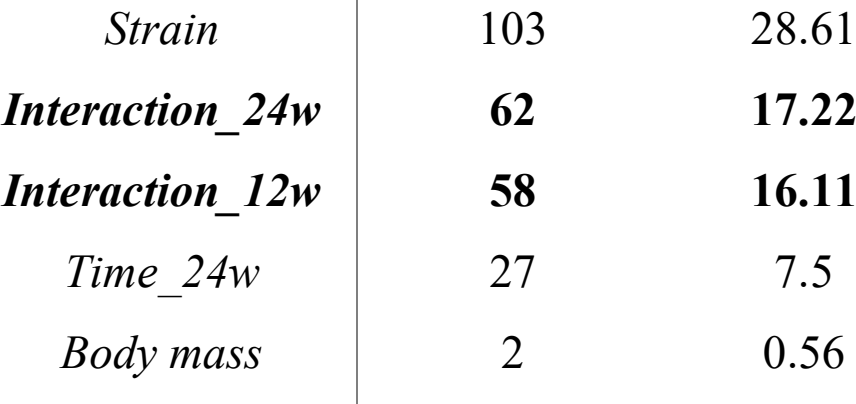
Differentially abundant pathways identified by DESeq2.

| ***Variable*** | ***N Pathways*** | ***Percent*** |
|---|---|---|
| *Time_12w* | 108 | 30 |
| *Strain* | 103 | 28.61 |
| ***Interaction_24w*** | **62** | **17.22** |
| ***Interaction_12w*** | **58** | **16.11** |
| *Time_24w* | 27 | 7.5 |
| *Body mass* | 2 | 0.56 |

Number and percentage of significantly differentially abundant microbial pathways identified by DESeq2 across experimental variables.

### Strain-dependent temporal dynamics of predicted microbial functional pathways

We identified 120 pathways significantly associated with the strain-time interaction (FDR < 0.05), mainly involving Degradation, Utilization, Assimilation, Generation of precursor metabolites and energy and Superpathways. Predicted biosynthesis pathways were more abundant in Sprague Dawley (SD) rats at week 12, associated with *Pseudoflavonifractor*, *Blautia*, and *Dorea*. By week 24, these pathways were more abundant in Wistar (Wi) rats, associated with *Clostridium XVIII, Akkermansia*, and *Blautia*. Network and Sankey analyses showed overlap between these taxa and those identified by MaAsLin2. Overall, the results suggest an earlier shift in predicted microbial functional profiles in SD rats, followed by greater changes in Wi rats by week 24, while SD profiles remained relatively stable after week 12 (Figure 5, Supplementary Table 13 and 14 and Supplementary Figures 5 and 6).

At baseline, both SD and Wi strains like *Prevotella* among their shared microbial members. By 12 weeks of high-fat/high-sucrose (HFHS) diet exposure, both strains underwent a compositional shift, with new microbial taxa emerging in both strains. During this phase, SD showed a greater enrichment of biosynthesis-related pathways compared to Wi, suggesting a more pronounced metabolic response to the diet. At 24 weeks, Wi rats showed further changes in microbial composition, accompanied by an increase in the predicted abundance of biosynthesis-related pathways to levels exceeding those in SD rats. In contrast, microbial composition in SD rats remained relatively stable compared with week 12. (Figure 5).

These functional predictions linked time-associated taxa to pathways involved in carbohydrate fermentation, amino acid biosynthesis, and energy metabolism. *Ruminococcus* and *Blautia* were positively associated with glycolysis and anaerobic carbohydrate metabolism, whereas *Prevotella*, *Bacteroides*, and *Barnesiella* showed negative associations. These patterns may reflect changes in microbial substrate utilization and fermentation during high-fat/high-sucrose feeding, consistent with previous findings ^15^ (Figure 5, Supplementary Table 13 and 14 and Supplementary Figures 5 and 6).

## Discussion

In this study, we investigated changes in the gut microbiota of Wistar (Wi) and Sprague Dawley (SD) rats during 24 weeks of high-fat, high-sucrose (HFHS) feeding and their associations with host biomarkers, including zonulin and LPS. SD rats showed a transient increase in microbial diversity followed by a return toward baseline levels, whereas Wi rats exhibited more pronounced compositional and predicted functional changes over time. These distinct trajectories suggest that host background influences microbiome responses to prolonged HFHS feeding, potentially contributing to differences in host inflammatory responses and OA-related processes ^16^.

### Less Diverse trajectories in SD rats Microbiota vs Dynamic and Diverse Microbiota in Wi rats

At baseline, Sprague Dawley rats showed significantly lower Shannon diversity than Wistar rats, alongside a higher relative abundance of Bacteroidetes and lower abundance of Firmicutes. Similar associations between these bacterial groups and microbial diversity have been reported in humans^17^.Consistent with previous population-level studies demonstrating unhealthy diet practices (e.g. high consumption of fast food and sugar) negatively correlated with the microbial alpha diversity ^18^, we showed that HFHS diet reduced the Shannon diversity over time in Wistar rats. However, this temporal variation following diet intervention was non-significant in SD rats. These patterns are similar with previous studies showing that food-microbe interactions were highly individualized ^19^, and host genetic background is a major determinant of gut microbiota composition ^20^ and suggest that the two strains may differ not only in their baseline microbial community but also in their capacity to respond to dietary perturbations.

The greater compositional variability observed within Wi animals indicates potentially reflecting more heterogeneous responses to HFHS feeding. Their higher baseline diversity may provide a broader range of taxa that respond differently to dietary changes, possibly contributing to the more pronounced functional shifts observed in this strain ^21, 22^. This variability may also partly explain the greater number of exploratory associations between microbial taxa and host biomarkers in Wistar rats, although these associations require further validation ^23,24^.

Surgical induction of osteoarthritis did not significantly alter gut microbiome composition, although effects shared by both procedures cannot be excluded. Microbial changes during follow-up were primarily associated with time point and rat strain under sustained HFHS feeding. Although joint damage and metabolic alterations were previously characterized in this cohort ^9^, we did not detect correlations with the microbial features assessed.

### When the same diet meets different hosts: divergent microbial outcomes

Multivariate analysis using MaAsLin2 identified several bacterial taxa associated with host strain and temporal progression, suggesting strain-dependent microbial trajectories of the gut under prolonged high-fat, high-sucrose dietary exposure. One of the most important findings was the pattern of Clostridium cluster XIVa and XVIII, two groups within the class Clostridia that include bacteria implicated in regulatory T-cell modulation and immune homeostasis^25^. In addition, Clostridium XIVa two groups within the class Clostridia that include bacteria implicated in regulatory T-cell modulation and immune homeostasis^25^. Cluster XIVa also includes important butyrate-producing bacteria. Butyrate, a short-chain fatty acid generated through microbial fermentation of non-digestible dietary carbohydrates, provides energy for colonocytes, supports intestinal barrier integrity through the regulation of tight junctions and mucus production, and contributes to immune regulation ^26^.

Its abundance was significantly associated with time point, strain, and body mass, suggesting that changes over time may depend on strain and body mass. Both strains showed increased XIVa abundance at 12 weeks, but their trajectories diverged by 24 weeks: SD rats showed a decline in XIVa alongside an increase in XVIII, whereas Wistar rats maintained XIVa levels. These patterns suggest strain-dependent microbial adaptation over time, potentially influenced by diet, host background, and metabolic status. Strain-specific responses to surgery, potentially involving differences in postoperative pain or activity, may also have contributed to the changes between weeks 12 and 24 and cannot be excluded. In SD rats, the decline in cluster XIVa may suggest reduced butyrate-producing potential. Although zonulin increased over time, no adjusted associations with microbial taxa were significant, leaving a possible link to intestinal barrier changes unconfirmed. ^27^.

At the strain level, two genera within the *Lachnospiraceae* family, *Blautia* and *Dorea* emerged as taxa enriched differentially in Wistar and SD rats, respectively. Both are reported key gut commensal genera that ferment dietary fibers and carbohydrates to produce short chain fatty acid (SCFA), however, they differ in the SCFA profile and clinical relevance. *Blautia*, is generally associated with anti-inflammatory activity and metabolic homeostasis under high-fat dietary conditions, while the functional role of *Dorea* remains context-dependent ^28,29^ and has been positively associated with the level of rheumatoid factor ^30^. The enrichment of *Dorea* in SD rats and *Blautia* in Wistar rats during HFHS feeding may relate to the bone and local inflammatory differences reported by Warmink and colleagues^6^. However, neither genus was significantly correlated with the measured joint parameters, so their role remains unclear.

Despite distinct differences in microbiome composition and richness at strain level, SD and Wistar rats share similar declines in the abundance of beneficial bacteria in response to prolonged high-fat-high-sucrose diet exposure. *Prevotella* and *Barnesiella,* which turn dietary fibers into SCFA to regulate gut metabolic homeostasis^31,32^, decreased progressively over time in both strains. Given the dietary context both genera thrive under fiber-rich conditions and have been well documented to decrease under Western-style or high-fat dietary exposure ^33^. Their decline may therefore reflect an unbiased diet-driven restructuring of the microbiota.

Wistar rats showed higher baseline Shannon diversity, enrichment of *Blautia*, and maintenance of butyrate-producing taxa, suggesting greater microbial resilience during HFHS feeding. SD rats had lower baseline diversity and a subsequent decline in cluster XIVa. Low microbial diversity has been linked to greater susceptibility to immune, metabolic, and inflammatory disorders ^34,35^. These differences may help explain the more severe osteoarthritic changes previously reported in SD rats ^6^. However, the absence of significant correlations with joint parameters means that this proposed connection remains hypothetical.

Reduced SCFA production and loss of SCFA-producing bacteria have been associated with impaired intestinal barriers and inflammation ^36–38^. Higher synovitis scores were associated with lower *Ruminococcus* abundance in SD rats and lower *Bacteroides* abundance in Wistar rats, but neither association remained significant after FDR correction.

### From composition to function: distinct metabolic paths shaped by the host and time

Different gut composition imparts different pathophysiological functions in the hosts ^34–36^. In this study, we first revealed a coherent strain-specific pattern of microbiome remodeling under HFHS conditions. By integration of taxonomic, functional, and association analyses, we further showed that SD and Wistar rats differed in 120 functional pathways driven by strain-specific and time-dependent microbial composition.

These strain-specific trajectories suggest two distinct ecological responses to sustained obesogenic diet exposure. In SD rats, despite their lower baseline microbial richness showed an early, functionally complex response at week 12, engaging four functional classes including integrated amino acid-related superpathways (Supplementary Table 12), that subsequently reverted toward baseline-like levels by week 24, both functionally and in alpha diversity. This pattern suggests a transient response, with some microbial features returning toward baseline values by week 24, though this apparent stability should not be interpreted as favorable. In contrast, Wi rats displayed a more limited early response but progressive, sustained functional restructuring through week 24, marked by increased biosynthetic pathway representation alongside a modest recovery in alpha diversity. This modest recovery in richness may have introduced additional taxa contributing previously underrepresented biosynthetic functions, consistent with the general expectation that greater taxonomic richness captures a broader functional repertoire within a community.

During HFHS feeding, both strains showed a decline in the fiber-fermenting genus *Prevotella*, consistent with previous reports ^39^. In Wistar rats, increases in *Clostridium* cluster XIVa and *Blautia* suggest a possible shift toward acetate- and butyrate-producing communities ^33,40^ *. Blautia*, in particular, was reported to maintain gut mucus functional integrity under low-fiber consumption ^41^. In SD rats, increased *Akkermansia* may favor mucin fermentation and SCFA cross-feeding ^42,43^. Although, SCFAs in general were considered to exert benefical effects on OA by attenuating cartilage degradation ^44,45^, their microbial sources may have different associations with arthritis severity ^46^. Direct SCFA measurements are needed to clarify these potential links to joint health ^39^.

## Limitations

Several limitations should be considered. First, differences between taxa identified by correlation analysis and MaAsLin2 may reflect methodological differences, as correlations were explored only at week 24, whereas MaAsLin2 included data from all time points. Second, PICRUSt2 predictions based on 16S rRNA sequencing estimate microbial functional potential rather than actual metabolic activity and require validation through metabolomic profiling. Finally, the absence of non-surgical and chow-fed control groups prevents separating the effects of HFHS feeding and surgery from aging or other time-dependent factors. The groove–sham comparison also cannot detect effects shared by both procedures.

## Conclusion

Our findings demonstrate that gut microbiome composition and predicted functional profiles differ between Wistar and Sprague Dawley rats during prolonged high-fat, high-sucrose feeding. Sprague Dawley rats showed an earlier, transient microbial response, whereas Wistar rats exhibited more sustained changes in microbial composition and predicted metabolic pathways. These findings highlight the importance of host background in shaping microbiome responses to dietary exposure and should be considered when interpreting microbiome studies using different rat strains.

## Author Contributions

[L.J.F-R]: Conceptualization, Data curation, Formal analysis, Investigation, Methodology, Visualization, Writing original draft. [K.W]: Conceptualization, Data sources, Methodology, Supervision,, Writing – review and editing. [S.Z]: Writing – review and editing. [G.B, L.J.F-R, K.W, S.Z, J.L-R]: Conceptualization, Investigation, Methodology, Supervision, Writing – review and editing. All authors read and approved the final manuscript.

## Acknowledgements

The authors would like to thank Dr.Victor Lopez from the University of Kiel for his valuable scientific input and critical observations during the development of this work. The authors acknowledge the personnel at the FIMM High Throughput Biomedicine Unit, which are hosted by the University of Helsinki and supported by HiLIFE and Biocenter Finland, for their expert technical assistance. The authors used Claude (Anthropic, claude.ai) to assist with code development, and language editing of the manuscript. All scientific content, were independently developed and verified by the authors.

## Software

We wrote an R script to process 16S rRNA sequencing data and analyze diversity, differential abundance in the rat gut microbiome, and differential functional pathways to be useful to others working with similar microbiome datasets. The code is available on GitHub (git clone https://github.com/ljforeror/rat_microbiome_analysis.git), with a permanent DOI through Zenodo (DOI 10.5281/zenodo.21671359).

The code is released under the MIT License (https://opensource.org/licenses/MIT). Part of it was written with some help of Claude (Anthropic, claude.ai), as disclosed per the ASM Generative AI Policy. The repository is public, requires no registration, and anyone can open issues or submit changes without prior approval.

## Data Availability

Raw 16S rRNA amplicon sequencing data generated in this study have been deposited in the NCBI Sequence Read Archive under BioProject accession number PRJNA1504023.

